# Apoptotic Caspases Limit Drug-Induced Inflammatory Response in Small Cell Lung Cancer

**DOI:** 10.64898/2026.12.03.770233

**Authors:** Shaliny Sothyratnam, Marcel A. Dammert, Hannah L. Tumbrink, Paula Zickler, Anastasia Dekker, Katharina Winkels, Ariadne Androulidaki, Christian Doreth, Alessia Nottebrock, Lioba Koerner, Manolis Pasparakis, Holger Grüll, Johannes Lindemeyer, Filippo Beleggia, Silvia von Karstedt, Lisa M. Fröhlich, Johannes Brägelmann, Martin L. Sos

## Abstract

Small-cell lung cancer (SCLC) is an aggressive malignancy characterized by an immunologically cold tumor microenvironment (TME) and limited long-term therapeutic responses. Although apoptotic caspases are central mediators of programmed cell death, their role in regulating tumor immunogenicity remains poorly understood. Here, we employed spatial, single-cell and bulk transcriptomic analyses of in vitro and in vivo SCLC models, to demonstrate that SCLC cells exhibit high basal caspase activity that is, however, disconnected from their cell death commitment. Instead, caspase suppression during cytotoxic treatment markedly enhances inflammatory signalling, characterized by the activation of interferon (IFN)- and NF-κB-associated transcriptional programs and increased expression of inflammatory chemokines. Notably, disruption of mitochondrial apoptosis through *BAX/BAK* depletion substantially reduces cell death without abolishing inflammatory signalling, suggesting that cell death execution and inflammatory activation can be uncoupled. In autochthonous SCLC mouse models, combined caspase inhibition and cytotoxic treatment increases intratumoral T-cell abundance. Moreover, *Casp9*-deficient tumors exhibit enhanced inflammatory and antigen-presentation programs even in the absence of chemotherapy, accompanied by alterations in the immune microenvironment and improved responses to cisplatin-etoposide treatment. Overall, our data suggest that caspases may represent therapeutically actionable targets to reprogram the TME of SCLC and improve the efficacy of chemotherapeutic regimens.

## Introduction

Small-cell lung cancer (SCLC) accounts for approximately 15% of lung cancer cases and is characterized by aggressive disease progression, frequent relapse after initial treatment responses, and poor long-term survival (1–4). For extensive-stage SCLC, platinum-based chemotherapy combined with immune checkpoint inhibition is standard first-line treatment, yet durable therapeutic benefits remain rare (5–7). Therapeutic efficacy is further limited by a frequently immunosuppressive tumor microenvironment (TME), with many SCLC tumors exhibiting low major histocompatibility complex class I (MHC-I) expression, impaired antigen presentation, and limited infiltration by cytotoxic T cells (8,9). Therapeutic targeting of DNA damage response (DDR) pathways, including CHK1 inhibition, have also been explored in SCLC with CHK1 inhibition inducing cytotoxicity as well as activation of the innate immune cGAS-STING pathway in preclinical SCLC models (10–14), resulting in increased expression of type I interferon (IFN) and inflammatory chemokines. However, so far CHK1 inhibitors have shown limited clinical efficacy as monotherapies (15). Thus, strategies that combine enhanced tumor immunogenicity with high therapy-induced tumor cell death are urgently needed.

Beyond immune evasion, SCLC exhibits distinct alterations in apoptotic regulation. A shift towards pro-apoptotic signalling triggers BAX/BAK-mediated mitochondrial outer membrane permeabilization (MOMP), followed by activation of caspase-9 and downstream executioner caspases-3 and -7. The extrinsic apoptotic pathway is frequently impaired through suppression of *CASP8* expression, whereas components majorly involved in the intrinsic apoptotic machinery, including *CASP3*, *CASP7*, *BAX*, and *BAK*, remain expressed or are upregulated and are counterbalanced by anti-apoptotic BCL-2 family proteins (16–18). Importantly, apoptotic caspases also function as suppressors of inflammatory signalling, including through cleavage of innate immune sensors such as cGAS and MAVS, thereby limiting type I IFN responses (19–21). Thus, the apoptotic machinery may determine not only whether a tumor cell dies, but also the inflammatory consequences of its death. Although inhibition of apoptotic caspases might be expected to protect tumor cells from cell death, previous studies have demonstrated that caspase suppression during cytotoxic stress can promote inflammatory responses associated with an immunogenic cell death (ICD)(21–25). Moreover, ICD is often accompanied by ER stress and the activation of the integrated stress response (ISR) (26–28). However, whether caspase inhibition during therapeutic stress can preserve tumor cell killing while promoting an immunogenic inflammatory response remains unclear.

Here, we demonstrate that despite elevated basal caspase 3/7 activity in SCLC, apoptotic caspases are not strictly required for drug-induced cell death. Instead, caspase suppression during cytotoxic treatment promotes pronounced inflammatory signalling, characterized by the activation of IFN- and NF-κB-associated transcriptional programs. Interestingly, while *BAX/BAK* depletion substantially reduces cell death, inflammatory signalling remains largely unaffected, suggesting that cell death execution and inflammatory activation can be uncoupled. In vivo, combined caspase and CHK1 inhibition increases intratumoral T-cell abundance, while caspase-9 deficiency promotes inflammatory and antigen-presentation programs even in the absence of chemotherapy and is associated with improved responses to cisplatin-etoposide treatment. Together, these findings identify apoptotic caspases as regulators of tumor immunogenicity and suggest that targeting caspase activity may represent a therapeutic strategy to promote immunogenic cell death in SCLC.

## Material and Methods

### Cell culture

All human cell lines were obtained from ATCC. Murine SCLC cell lines (RP181 and RP1380) were derived from internally generated mouse models. All human and murine SCLC cell lines, except H1048 and RP spheroid cell lines, were cultured in RPMI 1640 supplemented with 10% FCS (Gibco) and 1% PenStrep (Gibco). H1048 and RP spheroid cell lines were cultured in DMEM/F12 (Gibco) supplemented with 10% FCS and 1% PenStrep. Additionally, Transferrin (10 µg/ml), Sodium Selenite (30 nM), Hydrocortisone (10 nM), ß-Estradiol (10 nM) and Insulin (10 µg/ml) were added to the culture medium (Sigma-Aldrich). Cells were kept at 37°C under an atmosphere of 5% CO_2_. Cells were routinely maintained using 0.25% Trypsin-EDTA for human cell lines or TrypLE™ (Gibco) for murine spheroid cell lines. Cell line identity of human cell lines was confirmed by DNA profiling (short tandem repeat). *Mycoplasma* infection was routinely tested by PCR.

### Inhibitors and compounds

All inhibitors and compounds used were purchased from MedChemExpress. Etoposide was received from the pharmacy of University Hospital Cologne.

### Plasmids

All plasmids were purchased from Addgene. For CRISPR/Cas9-mediated gene editing sgRNAs were cloned into lentiCRISPRv2 backbone. Plasmids containing sg*BAX* and sg*BAK* were kindly provided by the lab of Joel Riley at the University of Innsbruck. The following sgRNAs were used: sg*BAX* 5’-GGTTGTCGCCCTTTTCTACT-’3; sg*BAK* 5’-TACACGTCTACCAGCAT GGC-’3; sg*CASP9* 5’-TCATAGATCTGGAGACTCGA-’3; sg*RELA* 5’-ATCTCCACATAGGGGCCAG-’3

### CRISPR/Cas9-mediated gene editing

Stable knock-out (KO) cell lines were generated using a lentiviral CRISPR-Cas9-System. To generate lentiviral particles HEK cells were co-transfected with control plasmid (empty Vector) or targeting sgRNA plasmids and viral packaging plasmids (psPAX2 and pMD2.G, Addgene) using Lipofectamine 3000 (Invitrogen™). After 48 h virus-containing supernatant was added to target cells together with 20 µg/ml polybrene (Merck). After 24 h, selection was induced by the addition of puromycin (Sigma-Aldrich) or blasticidin (Invitrogen™).

### Caspase 3/7 activity assay

Cells were plated in 96-well plates. After 24 h, cells were treated with designated drugs or controls for 48 h. Viability was measured using the Caspase-Glo Luminescent kit (Promega). Luminescence values were normalized to respective cell count. Staurosporine (STS) was used as a positive control for caspase activation at 0.5 µM.

### Longitudinal cell death analysis

For longitudinal analysis of cell death by live-cell imaging, cells were treated, stained with DRAQ7 (Abcam) as cell death marker and 5 µM CellEvent (Invitrogen) as marker for cleaved caspase 3/7 and placed into the IncuCyte S3 (Sartorius) for 48 h. Analysis of images was performed using the IncuCyte GUI 2020B Software (Sartorius AG, Göttingen, DE). The amount of DRAQ7 or CellEvent positive cells was normalized to the confluence.

### Flow cytometric analysis of cell death

To analyze the potential of cells to undergo cell death in the absence of apoptotic caspases, cells were treated with CHK1 inhibitor prexasertib or etoposide in combination with pan-caspase inhibitor QVD. After 72 h, cell death was measured as DAPI^+^ cells on the MACSquant16 Analyzer (Miltenyi). Mitochondrial integrity was detected by TMRM staining (diluted 1:1000, Thermo). Caspase activity was detected by CellEvent (Thermo) staining at 3 µM.

### Western Blotting

For extraction of proteins RIPA lysis buffer (Thermo) was supplemented with 1xComplete™ Mini protease inhibitor cocktail (Sigma-Aldrich) and 1x phosphostop (Roche). Samples were incubated on ice and centrifuged at 20 000xg and 4°C. Protein-rich supernatant was transferred to new tubes and BCA assay was performed according to manufacturer’s protocol. Lysates were prepared using 4x LDS-sample buffer (Thermo) and 10x sample reducing agent. Afterwards, samples were denatured at 70°C. Finally, 25 µg of protein were loaded into 4-12% BOLT^TM^ Bis-Tris gels (Life Technologies). After protein separation, transfer to Immobilon®-P PVDF Membrane (Merck) was performed via wet transfer. Consequently, the membrane was incubated with primary antibodies and secondary fluorescently conjugated antibodies in Blotting Accelerator (Proteintech). For quantification, membranes were imaged using the Odyssey® DLx Imaging System (LI-COR Biosciences, Nebraska, USA). Image analysis was performed using the Image Studio Lite Software (LI-COR Biosciences, Nebraska, USA).

Primary antibodies used were CASP9 (CST #9508), BAX (Santa Cruz #sc-20067), BAK (CST #3814), P65 (CST #8242), STING (CST #13647), MAVS (CST #3993), EI2FA (CST #9722), CHOP (CST #2895), ßACTIN (Santa Cruz #sc-47778), HSP90 (CST #4877). Secondary antibodies were anti-Rabbit 680 (CST #5366) and anti-mouse 800 (CST #5257).

### RNA isolation and qRT-PCR

Cells were treated for 48 h and total RNA was extracted using the Qiagen RNeasy Mini Kit, according to the manufacturer’s protocol. For cDNA synthesis, 700 ng RNA was used as input, gDNase digestion was performed and 5 x HiScript® RT SuperMix was used for reverse transcription (Vazyme). For qPCR, mastermix containing forward and reverse primers and 5x ChamQ Universal SYBR® qPCR Master Mix (Vazyme) was prepared. QPCR was performed using the QuantStudio™ 5 Real-Time PCR System (Thermo Fisher Scientific). All samples were measured as triplicates. Expression data were normalized to *ß-Actin* and to respective controls (*ΔΔC_T_*). Following primers were used*: CXCL10*_fwd 5’-GCAGGTACAGCGTACGGTTC-’3; *CXCL10*_rev 5’-CAGCAGAGGAACCTCCAGTC-’3; *MX1*_fwd 5’-CTGTAAATCTCTGCCCCTGTTAG-’3; *MX1*_rev 5’-TCGTGTCGGAGTCTGGTAAAC-’3; *CCL5*_fwd 5’-CCAGCAGTCGTCTTTGTCAC-’3; *CCL5*_rev 5’-CTCTGGGTTGGCACACACTT-’3.

### Flow cytometric analysis of mouse tumors

To analyze immune cell populations via flow cytometry lung tumors were minced in HBSS (Gibco), 10x Triple Enzyme Mix (1 g Collagenase IV (Sigma Aldrich), 100 mg Hyaluronidase (Sigma Aldrich), 20 000 Units DNase IV (Qiagen)) was added and samples were shaken for 1-3h at 80 rpm. Now, cells were washed, suspended in ACK lysing buffer (Gibco) for red blood cell lysis and washed again. Next, FcBlock (Miltenyi) was added to cells and single cell suspensions were stained with the desired antibodies for 15 min on ice in the dark, washed once with FACS buffer and resuspended in FACS buffer containing Zombie Yellow. Samples were then analyzed with the MACSquant16 Analyzer (Miltenyi). Fluorescence compensation was performed using compensation beads (#130-104-693), and the flow cytometer was calibrated using calibration beads (#130-093-607), according to the manufacturer’s instructions. Data analysis was performed using FlowJo (v11.2, Waters Biosciences). Murine antibodies used were CD45 (Miltenyi #130-110-665), CD3 (Miltenyi #130-119-793), CD8 (Miltenyi #130-123-914).

### siRNA knockdown

For siRNA mediated knockdown of TLR3, cells were transfected using Lipofectamine RNAiMAX with 10 pmol RNA following the manufacturers protocol with either control or siTLR3 RNA (ON-TARGETplus^TM^ siRNA pool, HorizonDiscovery). Cells were treated with respective compounds for 48 h after 24 h of transfection. Successful siRNA-mediated knockdown was confirmed by qPCR using the following *TLR3* specific primers: *TLR3*_fwd 5’-TGGTTGGGCCACCTAGAAGTA-’3; *TLR3*_rev 5’-TCTCCATTCCTGGCCTGTG-’3.

### Microscopy

For detection of nuclear p65, cells were seeded onto coverslips covered in either 0.1% gelatine solution (PAN Biotech) or 0.01% poly-L-ornithine (Sigma Aldrich). After 48 h of treatment, cells were fixed, permeabilized, blocked and incubated with anti-p65 (#8242, CST) antibody overnight at 4°C. The next day cells were stained with a secondary anti-rabbit or anti-mouse antibody (Invitrogen^TM^). Images were taken using a 63x oil objective on the TCS SP8 microscope (Leica Microsystems). Murine spheroid images were taken on Keyence BZ-X800 (Keyence) using a 4x magnification.

### Colony formation in 3D (Soft agar)

To test 3D colony formation of cells, cells were seeded into 0.6% agar on top of 1% bottom agar. After 24 h, cells were treated for 10 days, media with compounds was exchanged every 3 days. Consequently, cells were washed with PBS and stained with 0.01% crystal violet solution. Lastly, cells were washed with PBS twice a day for 1 week to remove background stain. Relative colony number was determined by calculating colony area relative to total area using Fiji.

### Bulk RNA sequencing from murine tissue and human cell lines

For murine derived tumors, fresh frozen tumor tissue was sectioned in 20 µM slices and homogenized using ceramic grinding balls. For human cell lines, cells were harvested using Trypsin (Gibco). Total RNA was extracted using the RNeasy Mini Kit (Qiagen). Extracted RNA was used to prepare 3′ UTR mRNA libraries using the Lexogen QuantSeq kit (Lexogen, Austria, Cat. No. 015.96) according to the standard protocol. Sequencing was performed on a HiSeq4000 or NovaSeq sequencer with a 1x100 bp protocol (Illumina). Raw data was aligned to the murine genome reference GRCm38.95 or human genome reference GRCh38/h38 using STAR aligner (29) and gene expression was quantified with RSEM as described previously (30,31). Differential gene expression analysis between vehicle-treated RP1380 Casp9KO and empty-vector (eV) tumors was performed using DESeq2 (v1.46.0). Genes with ≥10 counts in at least two samples were retained. Differential expression was assessed using Wald tests, and p-values were adjusted using the Benjamini–Hochberg method. Results were visualized as volcano plots showing log₂ fold changes and −log₁₀(p-values).

For human cell lines, differential gene expression analysis of GLC1, H1048, H82, and H1092 cells was performed using DESeq2 (v1.46.0). Technical replicates were collapsed where applicable, and cell-line differences were accounted for in the statistical models. Gene Ontology (GO) Biological Process enrichment was performed separately for up- and downregulated genes (|log₂FC| > 1, adjusted p < 0.05) using clusterProfiler (v4.14.6). Semantic similarities between enriched GO terms (adjusted p < 0.05) were calculated using GOSemSim (v2.32.0), followed by UMAP visualization and hierarchical clustering using Ward’s method. Hallmark gene set enrichment analysis was performed using fgsea (v1.32.4) with MSigDB Hallmark gene sets (15-500 genes), ranking genes by the DESeq2 Wald statistic. Pathways with adjusted p-values < 0.05 were considered significantly enriched.

### Single-cell RNA Sequencing from mice tissue

Lung tumors (RPM mice) or subcutaneous tumors (RP eV/Casp9KO) were isolated from mice and minced into small pieces. To obtain a single cell suspension, the tumor pieces were enzymatically dissociated with the tumor dissociation kit according to manufacturer’s protocol (Tumor Dissociation Kit, human #130-095-929, Miltenyi Biotec). Consequently, Red blood cell lysis was performed (ACK lysing buffer, Lonza, 2 min, RT) and single cells were filtered and washed with PBS. Dead cells were then removed from single cell suspension to obtain a viability >75 % by density gradient centrifugation using Ficoll-Paque (Sigma Aldrich). Viable cells were collected within the middle layer, washed two times with PBS and resuspended in 1X PBS containing 0.004 % BSA. Afterwards, Chromium Next GEM Single Cell 3’ Reagent Kits v3.1 and the Chromium controller (10x Genomic, USA) were used for scRNA library generation. Cells were prepared at a limiting dilution, such that the majority (∼90-99%) of generated gel in emulsion beads (GEMs) contained no cell, while the remainder largely contained only single cells. 10.000 cells per sample were targeted. Upon dissolution of the Single Cell 3’ Gel Bead in a GEM, primers containing an Illumina R1 sequence (read 1 sequencing primer), a 16 bp 10x Barcode, a 12 bp Unique Molecular Identifier (UMI) and a poly-dT primer sequence are added and mixed with cell lysate and Master Mix. Incubation of single cell GEMs produces barcoded, full-length cDNA from poly-adenylated mRNA. Subsequently, GEMs are dissolved, the pooled fractions are recovered and isolated using silane magnetic beads. Full-length, barcoded cDNA is then amplified by PCR to generate sufficient mass for library generation. Enzymatic Fragmentation and Size Selection are used to optimize the cDNA amplicon size prior to library generation. P5, P7, a sample index and R2 (read 2 primer sequence) are added during library generation via End Repair, A-tailing, Adaptor Ligation and PCR. A Single Cell 3’ Library comprises standard Illumina paired-end constructs which begin and end with P5 and P7. Libraries were pooled and sequenced on a NovaSeq 6000 sequencer (Illumina, USA) aiming at >50k reads/cell. Resulting FASTQ-files were processed using the Cellranger Pipeline 6.0.0 (10x Genomics, USA) including alignment to GRCm38.

Single-cell RNA sequencing data from RPM tumors treated with vehicle, prexasertib, emricasan, or their combination, and RP1380 tumors expressing empty vector (eV) or Casp9KO (Casp9KO), were analyzed using Seurat (v5.4.0) in R. Generation of gene-expression count matrices, cells with >300 and <6,000 detected genes and <15% mitochondrial transcripts were retained for downstream analysis. Data were normalized using SCTransform, with mitochondrial transcript percentage included as a regression variable. Principal component analysis (PCA) was performed, and the first 20 (RPM) or 30 (RP1380) principal components were used for nearest-neighbor graph construction, clustering (resolution = 0.2 for RPM and 0.3 for RP1380), and uniform manifold approximation and projection (UMAP). Cell-type identities were assigned using Azimuth with the Mouse Lung Cell Reference (LungMAP/Mouse Lung CellRef Seed). Data processing and visualization were performed using Seurat (v5.4.0), dplyr (v1.2.0), tidyr (v1.3.2), and ggplot2 (v4.0.2).

### Single-cell RNA sequencing from patient material

Publicly available single-cell RNA sequencing (scRNA-seq) data were obtained as a Seurat object from CZ CELLxGENE Discover (collection: HTAN MSK – Single cell profiling reveals novel tumor and myeloid subpopulations in small cell lung cancer; dataset ID: 36993b51-c3f1-4d6f-a0ac-173c64fe7542) (9). Analyses were restricted to treatment-naïve patients, comprising seven SCLC patients, twelve lung adenocarcinoma (LUAD) patients, and four normal lung donors. Data were analyzed using Seurat (v5.4.0) in R. SCTransform normalization was performed separately for each patient, with mitochondrial transcript fraction included as a regression variable. Patient-level integration was performed using SCT-based integration with reciprocal principal component analysis (RPCA) and 3,000 integration features. The first 30 principal components were used for nearest-neighbor graph construction, clustering (resolution = 0.1), and uniform manifold approximation and projection (UMAP).

For comparisons between SCLC, LUAD, and normal lung, tumor cells were identified based on the published cell-type annotations. Cells annotated as SCLC, SCLC-A, SCLC-N, or SCLC-P were classified as SCLC tumor cells, cells annotated as NSCLC were selected from LUAD samples, and for normal lung samples, epithelial cells were included. Gene expression was extracted from the Seurat object, and mean expression was calculated for each patient within the respective cell population. Differences between SCLC, LUAD, and normal lung were assessed using Kruskal-Wallis tests. For paired comparisons within SCLC samples, cells were classified as tumor or non-tumor based on their published annotations, and mean expression was calculated separately for each compartment within each patient. Differences between paired tumor and non-tumor populations were assessed using two-sided paired Wilcoxon signed-rank tests. Data processing, statistical analysis, and visualization were performed using Seurat (v5.4.0), dplyr (v1.2.0), tidyr (v1.3.2), and ggplot2 (v4.0.2).

### In vivo experiments and mouse models

All animal studies were approved by the local animal welfare authorities. RPM (*Rb1^fl/fl^Trp53^fl/fl^Myc^T58A/T58A^*) mice were derived from Jackson Laboratory (stock no. 029971). To induce lung tumors, mice were anaesthetized with Ketavet (100 mg/kg) and Rompun (20 mg/kg) at 8-12 weeks of age and were infected with 10^6^ - 10^8^ plaque-forming units of Ad5-CMV-Cre or Ad6-CGRP-Cre (University of IOWA) by intratracheal instillation. Three weeks after tumor induction, mice were anaesthetized with 2.5% isoflurane and monitored weekly by Magnetic Resonance Imaging (MRI) using a 3 T scanner (Achieva®, Philips Inc.). Upon detection of tumors on T_2_-weighted images, mice were randomized into the respective groups and treated with vehicle, emricasan, prexasertib or the combination. Emricasan was injected thrice a week intraperitoneally (20 mg/kg) and prexasertib twice a week subcutaneously (10 mg/kg). Mice were sacrificed when humane endpoints were reached or 28 days after treatment start.

For the syngeneic mouse model, C57BL/6J mice (Janvier) were injected with 1.5-3x10^6^ cells per flank for the desired models (RPeV or CASP9KO cells) while inhaling isoflurane as narcosis. Mice were grouped into treatment groups once tumors reached 100 mm^3^. Mice were treated with either vehicle or chemotherapy for a maximum of 4 cycles (5 mg/kg cisplatin once a week i.p., and 10 mg/kg etoposide 3 times a week i.p.). Mice weight and tumor volume were monitored four times a week. Following ethical regulations, mice were sacrificed when at least one of its tumors reached a volume of 1500 mm^3^ or a tumor length of 15 mm.

### Spatial Transcriptomics

Formalin-fixed paraffin-embedded (FFPE) subcutaneous tumors were processed for spatial transcriptomics. From each tumor, a 2 mm tissue punch was collected and embedded into a paraffin tissue microarray mold. Sections were cut from the tissue microarray and mounted onto Epredia™ SuperFrost Plus™ adhesion slides. H&E staining, probe hybridization, ligation, amplification, and library preparation were performed according to the 10x Genomics Visium HD FFPE protocol. Libraries were sequenced on an Illumina NovaSeq X Plus using a 25B flow cell with paired-end 100 bp sequencing. High-resolution H&E images were acquired and aligned to the Visium HD capture areas using Space Ranger (v4.0.1; 10x Genomics). Cell segmentation was performed using bin2cell (v0.3.3), integrating histological information from the H&E images. Cells were filtered using sample-specific quality thresholds based on detected gene numbers, mitochondrial transcript fractions, segment size, and image-derived features. Potential doublets were identified using scDblFinder (v1.24.0). Cell type annotation was performed using SingleR with curated mouse lung single-cell RNA-sequencing reference datasets, supported by lineage-specific marker expression and annotation confidence assessments.

Immune-cell fractions and relative immune-cell subtype abundances were compared between eV and CASP9KO tumors. Transcriptional programs were assessed in tumor cells using Seurat AddModuleScore with mouse MSigDB Hallmark gene sets for IFNα response, IFNγ response, inflammatory response and TNFα signalling via NF-κB, as well as curated gene signatures for IFN signalling, MHC-I antigen presentation, immunoproteasome components and Ifn-stimulated genes (ISGs).

For quantitative comparisons, raw gene-expression counts were aggregated separately for tumor and immune-cell populations within each tumor to generate pseudobulk profiles. Lowly expressed genes were removed using edgeR filterByExpr, followed by trimmed mean of M-values (TMM) normalization. Differential gene-set expression in tumor cells was assessed using the directional limma fry test following voom transformation. For visualization, mean log₂ counts per million (CPM) across genes within each signature were centered relative to the overall mean across tumors.

Potential tumor-to-immune communication was investigated using NicheNet based on scRNA-seq data. Genes upregulated in Casp9KO immune cells (Seurat Wilcoxon rank-sum test, adjusted P ≤ 0.05, log₂ fold change ≥ 0.1) defined the receiver response gene set, excluding predefined sex-associated genes. Candidate ligands were required to be expressed in at least 5% of sender cells in either condition and linked to receptors expressed in at least 5% of the pooled receiver population. The 20 highest-ranked ligands based on corrected area under the precision–recall curve (AUPR) and the 50 downstream response genes with the highest maximum ligand–target regulatory potential were retained.

For spatial validation, expression scores were calculated as the mean normalized expression of prioritized ligands, associated receptors and predicted downstream targets within individual cells of the respective sender and receiver populations. Score distributions were compared using exploratory cell-level Wilcoxon rank-sum tests. Differential expression of individual ligands and downstream targets was assessed using edgeR quasi-likelihood generalized linear models with robust dispersion estimation and visualized as TMM-normalized CPM.

### Statistical Analyses

Statistical analyses were performed as described in the figure legend for each experiment. Data are expressed as mean ± SEM with significance threshold at p < 0.05 unless otherwise indicated. All samples meeting proper experimental conditions were included in analyses. Statistical significance was determined as indicated in the figure legends using Prism software (v11.2, GraphPad Software, USA) or the statistical environment R (v4.6.2).

## Data Availability

The data generated in this study are available within the article and its supplementary data files. Raw data will be available upon publication within Gene Expression Omnibus (GEO).

## Results

### SCLC cells undergo cell death despite the suppression of caspase activity

To systematically dissect the role of the apoptotic machinery in SCLC, we first analyzed the expression of apoptosis-related genes *CASP3*, *CASP9*, *APAF1* and *CASP8* in single-cell RNA sequencing data from 7 SCLC and 12 LUAD patients, together with four tumor-adjacent normal lung samples from treatment-naïve patients (**Fig. 1A-B, Supplementary Fig. 1A-D**) (9). Compared with LUAD tumor cells and normal lung epithelial cells, SCLC tumor cells exhibited significantly higher expression of *CASP3* (p ≤0.001), *CASP9* (p ≤0.001) and *APAF1* (p ≤0.01), which encode components of the intrinsic apoptotic machinery (**Fig. 1A**). Expression of broadly expressed and epithelial-associated marker genes was additionally assessed across the analyzed cell populations (**Supplementary Fig. 1A-C**). Consistently, paired comparisons within SCLC samples revealed significantly elevated expression of *CASP3* (p ≤0.01), *CASP9* (p ≤0.05), and *APAF1* (p ≤0.01) compared to the adjacent non-malignant cells (**Fig. 1B**). *CASP8,* a key initiator of extrinsic apoptosis, was significantly downregulated in SCLC tumor cells, consistent with previous findings (**Supplementary Fig. 1D**) (16,17). Together, these observations indicate that SCLC tumor cells exhibit elevated expression of intrinsic apoptosis-associated genes.

**Figure 1:**
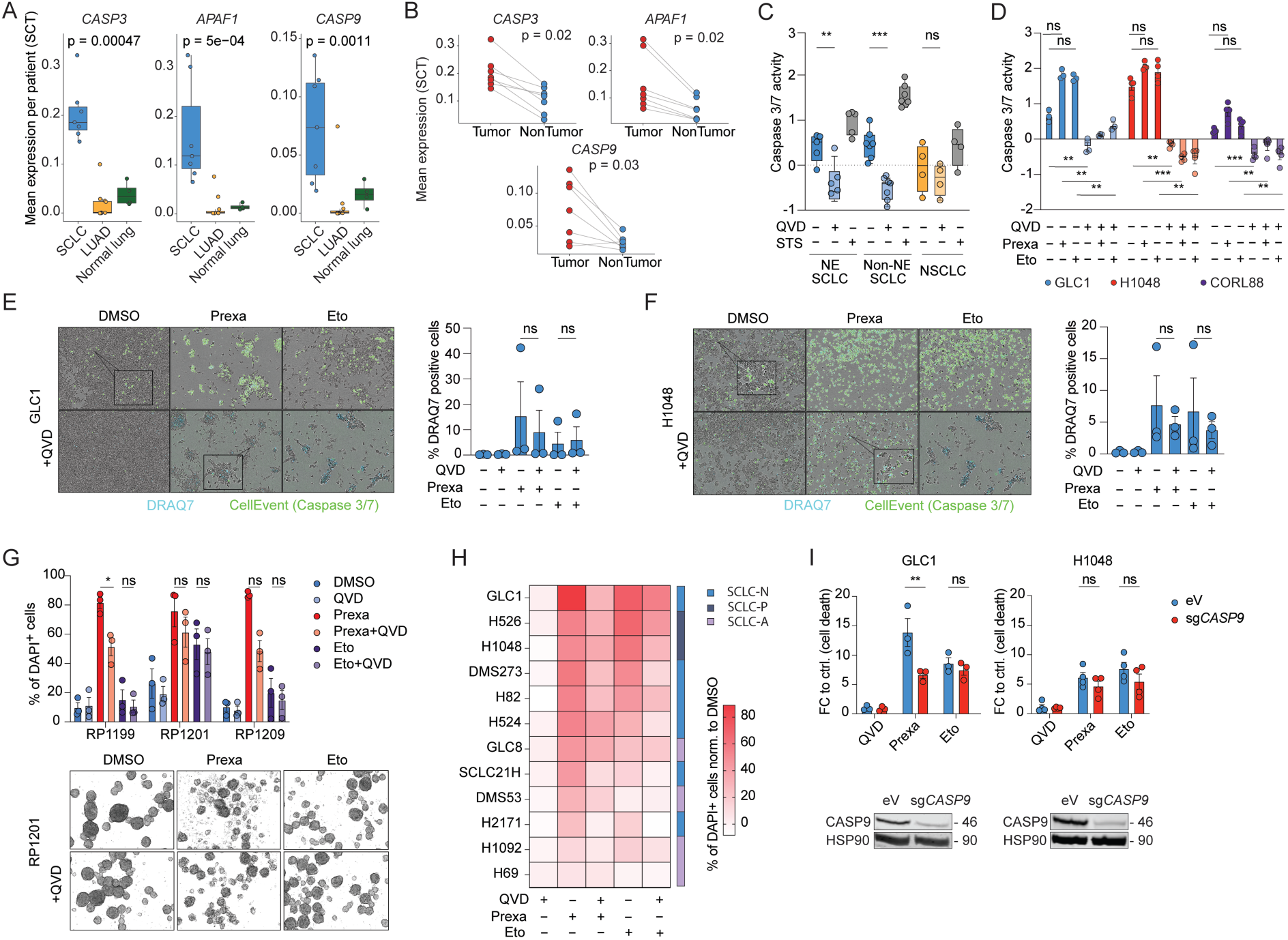
SCLC cells undergo cell death despite the suppression of caspase activity. **A** *CASP3*, *CASP9* and *APAF1* expression in SCLC, LUAD, or epithelial cells. Data were obtained from single-cell RNA sequencing data of 7 SCLC and 12 LUAD patients and four tumor-adjacent normal lung samples from treatment-naïve patients from Chan et al. (9). Statistical significance was tested by Kruskal-Wallis tests. **B** Paired tumor vs non-tumor expression of *CASP3*, *CASP9* and *APAF1* per SCLC patient. Statistical significance was tested by two-sided paired Wilcoxon signed-rank tests. **C** Caspase 3/7 activity of 14 different SCLC cell lines treated with 10 µM QVD for 48h and 0.5 µM staurosporine (STS) for 4h displayed as luminescent signal intensity normalized to total cell count, measured in triplicates by CaspaseGLO assay. Statistical significance was tested by paired t-test. **D** Caspase 3/7 activity in three different SCLC cell lines treated with 300 nM prexasertib, 1 µM etoposide and 10 µM QVD for 48h (n=3). Statistical significance was tested by unpaired t-test. **E-F** Analysis of cell death (DRAQ7, cyan) and caspase activity (CellEvent, green) of GLC1 (**E**) and H1048 (**F**) treated with prexasertib, etoposide and QVD by live-cell imaging for 48h (left, 10x magnification). Quantification of images, DRAQ7 signal was normalized to the confluency (n=3). **G** Cell death (DAPI) in murine SCLC spheroid cell lines treated with prexasertib, etoposide and QVD was measured by flow cytometry after 72h (n=3), corresponding images are shown below (4x magnification, zoomed in sections). **H-I** Cell death (DAPI) in 12 human SCLC cells (**H**) and CASP9KO cells (sg*CASP9*) (**I**) treated with prexasertib, etoposide and QVD was measured by flow cytometry after 72h (n=3), corresponding western blots for CASP9 are shown below for GLC1 (**I, left**) and H1048 (**I, right**). Statistical significance was tested by two-way ANOVA if not indicated otherwise. For all graphs, error bars represent the SEM, and p-values are specified as ***p ≤0.001; **p ≤0.01; *p ≤0.05; ns=non-significant.

To determine whether this expression pattern was accompanied by detectable caspase activity, we next measured enzymatic caspase 3/7 activity in 14 human SCLC cell lines using the Caspase-Glo 3/7 assay. Both neuroendocrine (NE) and non-neuroendocrine (non-NE) SCLC cell lines displayed substantial basal caspase 3/7 activity, which was suppressed by the pan-caspase inhibitor QVD (**Fig. 1C**). In contrast, NSCLC cell lines showed low caspase 3/7 activity that remained unperturbed by QVD treatment and the caspase signal only showed robust induction when treated with staurosporin (STS) (**Fig. 1C**). Having established that SCLC cells exhibit elevated basal caspase activity, we next investigated whether caspase activity could also be effectively suppressed during cytotoxic treatment. To this end, three SCLC cell lines were treated with the CHK1 inhibitor prexasertib or etoposide, either alone or in combination with QVD (**Fig. 1D**). Neither treatment substantially increased caspase-3/7 activity beyond basal levels. However, QVD effectively suppressed caspase-3/7 activity under all treatment conditions (**Fig. 1D**). In summary, these findings demonstrate that SCLC cells exhibit substantial basal caspase activity, which can be effectively inhibited even during cytotoxic treatment.

Next, we asked whether suppression of caspases would affect therapy-induced cell death execution. Therefore, we exposed GLC1 and H1048 cells, representing two distinct SCLC subtypes (NEUROD1 GLC1; POU2F H1048), to prexasertib or etoposide either alone or in combination with QVD and monitored cell death using DRAQ7 and CellEvent to measure caspase 3/7 activity by live-cell imaging (**Fig. 1E-F, Supplementary Fig. 1E-G**) (18,32). Under basal conditions, we detected caspase 3/7 but no DRAQ7 signal, indicating caspase activity in cells that had not yet lost plasma membrane integrity (**Fig. 1E-F, Supplementary Fig. 1E**). As expected, caspase activity was detected in both cell lines following cytotoxic treatment with either prexasertib or etoposide and substantially reduced by QVD (**Fig. 1E-F, Supplementary Fig. 1E**). However, DRAQ7-positive cells continued to accumulate under caspase suppression (**Fig. 1E-F**). Although caspase inhibition delayed cell death, it did not prevent it (**Supplementary Fig. 1F-G**). These observations suggest that SCLC cells can undergo drug-induced cell death even when downstream apoptotic caspase activity is suppressed. To determine whether this phenotype extends beyond individual cell lines, we examined a broader panel of human SCLC cell lines covering all major SCLC subtypes and GEMM-derived (RP model) murine ASCL1-positive SCLC spheroid cell lines (33). Across three independently derived murine spheroid cell lines, QVD had only limited effects on cell death induction by prexasertib or etoposide (**Fig. 1G**). Consistent with these findings, morphological analysis revealed disrupted spheroid structures with numerous detached dead cells following cytotoxic treatment, irrespective of caspase inhibition (**Fig. 1G, Supplementary Fig. 1H**). Similarly, the majority of the 12 human SCLC cell lines covering SCLC-A, SCLC-N, and SCLC-P subtypes retained substantial drug-induced cell death, despite QVD treatment, although the magnitude of this effect varied between models (**Fig. 1H**). To further substantiate these findings, we depleted *CASP9*, the initiator caspase of the intrinsic apoptotic pathway, using CRISPR/Cas9-mediated gene editing. Consistent with pharmacological caspase inhibition, *CASP9* depletion did not abolish drug-induced cell death in GLC1 and H1048 cells (**Fig. 1I**). Additional experiments on drug-induced cell death under caspase suppression including necrostatin-1 (Nec1s) did not support a major contribution of necroptosis in the tested cell lines (**Supplementary Figure 1I**). Collectively, these findings clearly demonstrate that despite substantial basal caspase activity, SCLC cells retain the ability to undergo drug-induced cell death even when caspase activity is suppressed.

### Caspase inhibition enhances cytotoxic stress-associated inflammatory responses in SCLC

Given the evident connection between caspase activity and inflammation (19,22–24), we tested the effect of a caspase proficient or caspase deficient cell death on inflammatory signalling in SCLC. To this end, we performed bulk RNA sequencing analysis of four SCLC cell lines (H82, H1092, H1048, GLC1) treated with prexasertib in combination with QVD or DMSO control (**Fig. 2A**). Interestingly, combined treatment induced transcriptional programs associated with IFNα/γ or NF-κB signalling (**Fig. 2A**). We observed a similar response for cells treated with etoposide and QVD when compared to control samples (**Supplementary Fig. 2A**). Gene ontology (GO) enrichment analysis further identified immune-related biological processes, including T-cell differentiation, regulation of adaptive immune responses, and type II IFN production, indicating the activation of inflammatory transcriptional programs in SCLC cells (**Fig. 2B, Supplementary Fig. 2B, Supplementary Table S1**). To validate these findings, we performed qRT-PCR in GLC1 (**Fig. 2C**) and H1048 (**Fig. 2D**), treated with prexasertib or etoposide in combination with QVD and measured expression of the inflammatory chemokines *CXCL10* and *CCL5*. Indeed, a robust increase, particularly in *CXCL10* expression was observed upon addition of QVD to cells treated with either prexasertib or etoposide (**Fig. 2C-D**). To determine whether this inflammatory phenotype could also be induced by genetic disruption of the intrinsic apoptotic machinery, we performed corresponding experiments in *CASP9*-deficient SCLC cells. Consistent with the pharmacological inhibition experiments, *CASP9* depletion enhanced inflammatory marker expression following cytotoxic treatment (**Fig. 2E, Supplementary Fig. 2C**). Together, these findings indicate that suppression of apoptotic caspase signalling enhances cytotoxic stress-associated inflammatory responses in SCLC, consistent with an inflammatory phenotype associated with immunogenic cell death (ICD).

**Figure 2:**
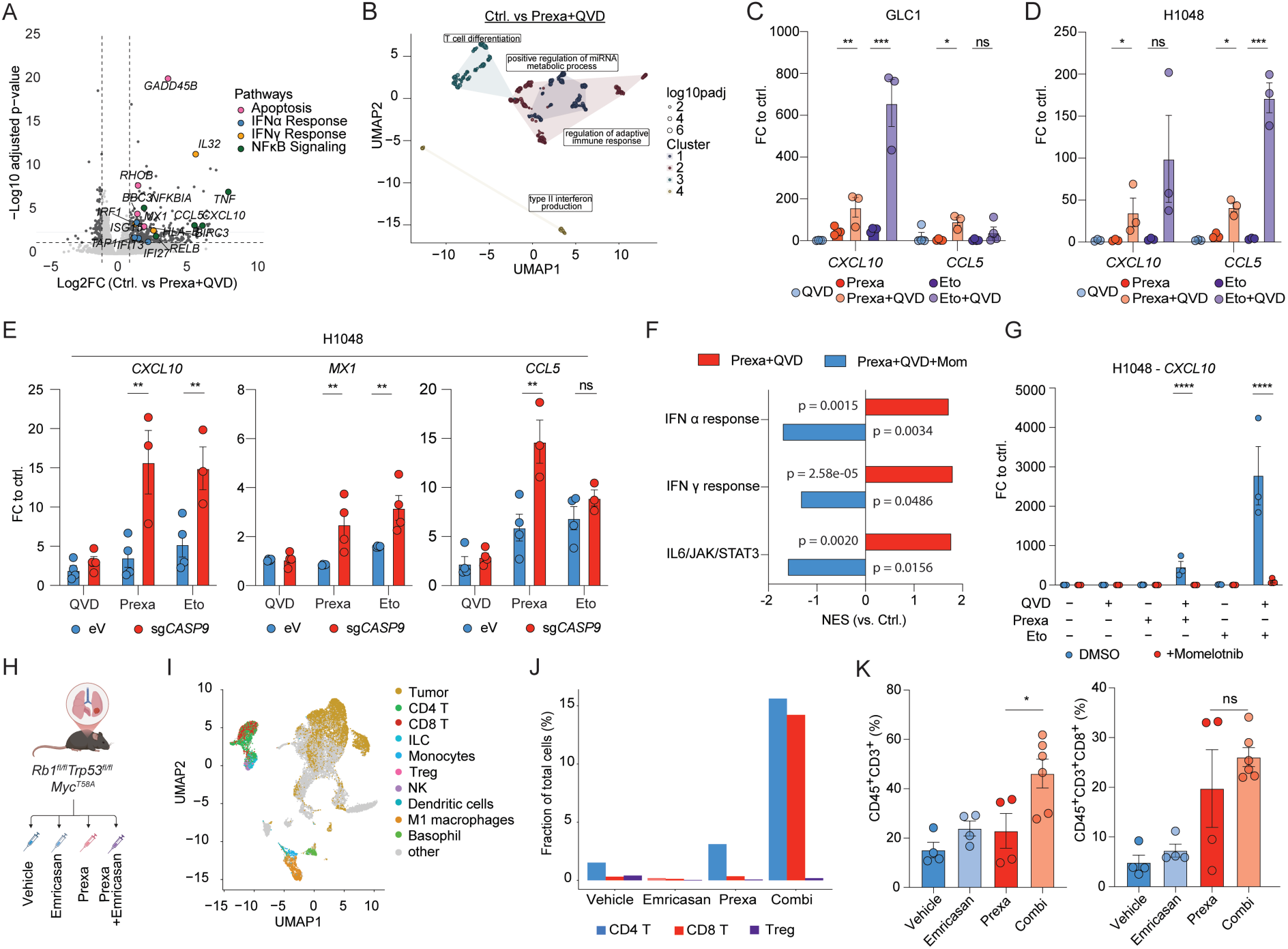
Caspase inhibition enhances cytotoxic stress-associated inflammatory responses in SCLC. **A-B** Volcano plot of differentially expressed genes (**A**) and semantic similarity plot depicting significantly enriched GO terms (**B**) in GLC1, H1048, H82, and H1092 after 48h of treatment with 300 nM prexasertib and 10 µM QVD with highlighted genes for apoptosis, IFNα, IFNγ and NF-_Κ_B signalling (**A**) and highlights for the most significant biological pathways per cluster (**B**) compared to control samples. **C-E** Expression of inflammatory markers in GLC1 (**C**) and H1048 (**D**) after 48h of treatment with prexasertib, 1µM etoposide and QVD (**C,D**) or CASP9KO (**E**), detected by RT-qPCR (n=3). **F** Geneset enrichment analysis (GSEA) of H1048 and GLC1 after 48h treatment with prexasertib and QVD with or without 1 µM momelotinib (Mom) compared to control samples. **G** Expression of inflammatory markers in H1048 after 48h of treatment with prexasertib, etoposide and QVD and 24h pretreatment with 1 µM momelotinib. **H** RPM mouse model and treatment overview of mice using 10 mg/kg prexasertib and 20 mg/kg emricasan or the combination. Created in BioRender. Sothyratnam, S. (2026) https://BioRender.com/sacyzgs. **I** UMAP of immune cell populations retrieved from single cell RNA-Seq data (n=1). All epithelial cells were defined as tumor cells. **J** Fractions of CD4/CD8 T cells and Tregs within RPM mice treated with vehicle, prexasertib, emricasan or the combination obtained from single-cell RNA-Seq data (**H**) (n=1). **K** Flow cytometric analysis of RPM tumors treated with vehicle, prexasertib, emricasan or the combination for CD3+ (**K**, left) and CD8+ (**K**, right) cells (n=4 and n=6 for combination).

Based on these observations, we tested whether JAK/STAT signaling could contribute to the induction of inflammation under caspase suppression. Treatment with the multikinase inhibitor momelotinib, with JAK/TBK1 activity, substantially reduced inflammatory transcriptional programs, including IFN-associated gene signatures, as determined by RNA-seq and qRT-PCR analyses (**Fig. 2F-G, Supplementary Table S2**). Treatment with a more specific JAK inhibitor Ruxolitinib recapitulated these findings (**Supplementary Fig. 2D**), further supporting the involvement of JAK-associated signalling in the inflammatory response. Notably, momelotinib did not substantially affect cytotoxic treatment-induced cell death (**Supplementary Fig. 2E**), suggesting that inflammatory signalling can be attenuated without markedly altering cell death execution.

To investigate whether these caspase-dependent inflammatory responses alter the tumor immune microenvironment (TIME), we extended our analysis to an autochthonous SCLC mouse model. RPM (*Rb1^fl/fl^Trp53^fl/fl^Myc^T58A^*) mice (18,34,35) were treated with vehicle, the orally available pan-caspase inhibitor emricasan, prexasertib or the combination, followed by snRNA sequencing of tumor-bearing lung tissue (**Fig. 2H**). Exploratory analyses of immune-cell populations indicated increased proportions of CD4- and CD8-positive T cells in tumor receiving combination treatment, whereas no changes were observed in regulatory T cells (Treg) or other immune-cell populations (**Fig. 2I-J**). Consistent with this observation, flow cytometric analyses of independent mouse lung tumor samples revealed a significant increase in CD3-positive T cells and a trend towards increased CD8-positive T cell abundance following combined treatment (**Fig. 2K**). Collectively, these findings demonstrate that caspase suppression enhances inflammatory transcriptional responses during cytotoxic treatment and suggest that this combination may promote a more immunogenic environment in SCLC tumors.

Statistical significance was tested by unpaired t-test. Statistical significance was tested by two-way ANOVA for all graphs if not indicated otherwise. For all graphs, error bars represent the SEM, and p-values are specified as ****p ≤0.0001; ***p ≤0.001; **p ≤0.01; *p ≤0.05; ns=non-significant.

### NF-κB is a key regulator of the inflammatory response during ICD

To identify relevant drivers of the inflammatory programs, we went back to the previously analyzed transcriptomic analyses of GLC1 and H1048 cells (**Fig. 2A-B, Supplementary Table S1**), comparing prexasertib or etoposide treatment alone with the respective combinations with QVD (**Fig. 3A, Supplementary Table S2)**. Gene set enrichment analyses revealed a pronounced induction of type I and II IFN as well as NF-κB following the addition of QVD to either cytotoxic treatment (**Fig. 3A, Supplementary Table S2).** As innate nucleic acid-sensing pathways have previously been implicated in inflammatory signalling in SCLC and other cancer types (10,30,36) we next investigated whether these pathways may contribute to the observed response. To this end, we generated STING and MAVS Kos as well as TLR3 knockdowns in two SCLC cell lines (**Fig. 3B-C, Supplementary Fig. 3A-B**).

**Figure 3:**
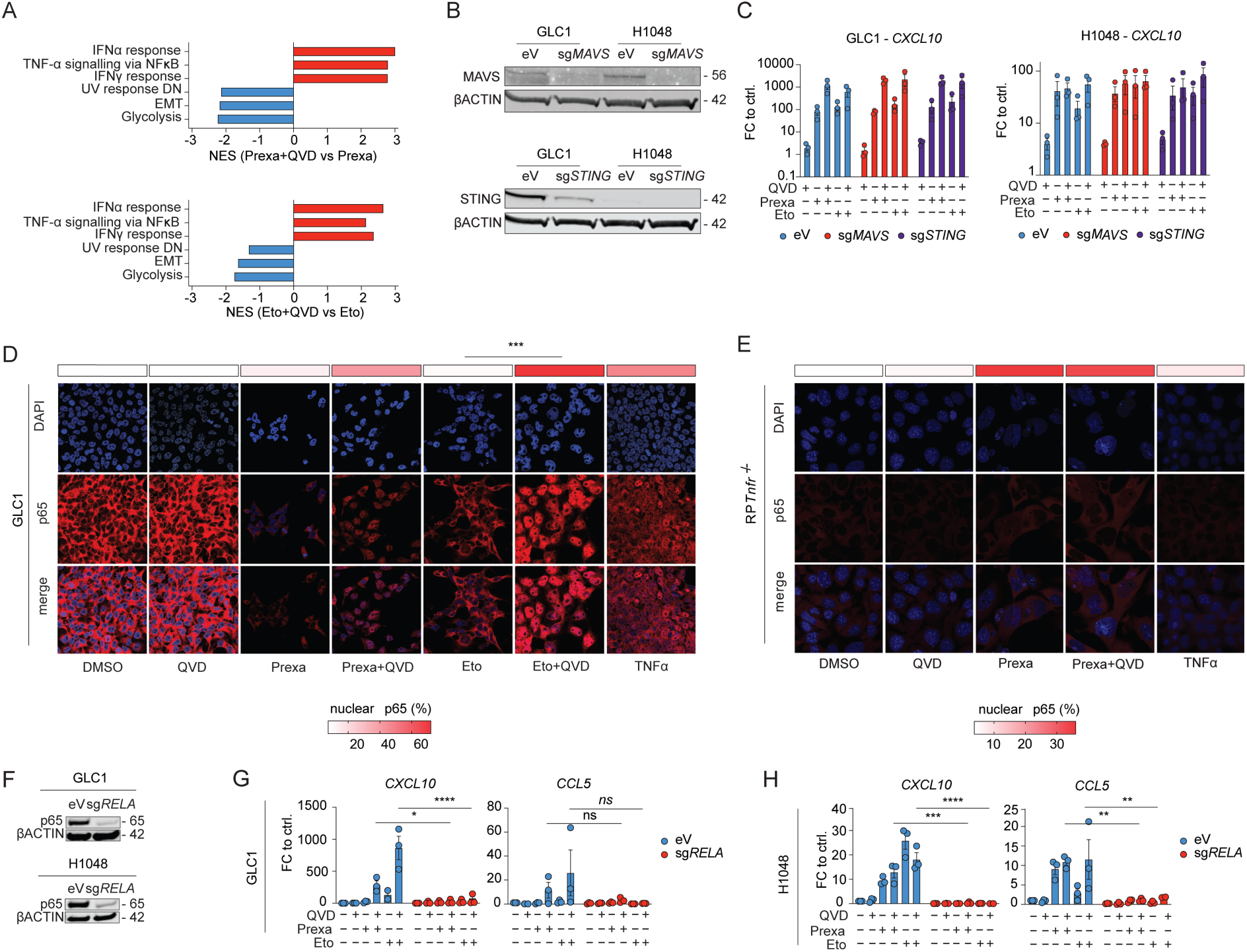
NF-κB is a key regulator of the inflammatory response during ICD. **A** Significantly enriched gene sets in GLC1 and H1048 comparing prexasertib (300 nM) and QVD (10 µM) treated cells to only prexasertib treatment (**top**) and cells treated with etoposide (1µM) and QVD to etoposide (**bottom**). Cells were treated with etoposide, prexasertib and QVD for 48h (n=3). **B** Western Blot of GLC1 and H1048 MAVS and STING KO cells (sg*MAVS*/sg*STING*). **C** Expression of inflammatory markers in GLC1 and H1048 STING KO, MAVS KO and control cells (eV) treated with etoposide, prexasertib and QVD for 48h. **D-E** Immunofluorescence staining of p65 in GLC1 (**D**) and RP*Tnfr^f^*^l/fl^ cells (**E**) after 48h of treatment with etoposide, prexasertib and QVD or 4h with 20 ng/ml TNFα (63x magnification, n=3), quantification was done using Fiji. **F** Western blot for p65KO (sg*RELA*) in GLC1 (**top**) and H1048 (**bottom**). **G-H** Expression of inflammatory markers in GLC1 (**G**) and H1048 (**H**) p65KO and control cells treated with etoposide, prexasertib and QVD for 48h. Statistical significance was tested by two-way ANOVA. For all graphs, error bars represent the SEM, and p-values are specified as ****p ≤0.0001; ***p ≤0.001; **p ≤0.01; *p ≤0.05; ns=non-significant.

However, none of these perturbations substantially reduced inflammatory marker expression following combined cytotoxic treatment and caspase inhibition, suggesting that the tested nucleic-sensing pathways are not essential for the observed inflammatory response under these conditions.

Given the pronounced enrichment of NF-κB associated transcriptional programs, we next investigated whether combination treatment promotes NF-κB activation. Immunofluorescence analysis revealed increased nuclear localization of the NF-κB subunit p65 following combined cytotoxic treatment and caspase inhibition, reaching levels comparable to TNFα-treated positive controls (**Fig. 3D, Supplementary Fig. 3C-D**). To determine whether this activation was dependent on TNF receptor (TNFR) signalling, we additionally examined nuclear p65 translocation in murine *Tnfr*-deficient SCLC cells (37). Nuclear p65 accumulation remained detectable following combined treatment suggesting that NF-κB activation can occur independently of TNFR signalling in this setting (**Fig. 3E**). Next, we investigated whether NF-κB contributes to the inflammatory response during the ICD in the absence of caspase activity. Therefore, we generated p65 (*RELA*) deficient cell lines (H1048 and GLC1) through CRISPR/Cas9-mediated genome editing and measured expression of inflammatory markers by qRT-PCR (**Fig. 3F**). Notably, *RELA* depletion markedly attenuated the induction of *CXCL10* and *CCL5* following combined cytotoxic treatment and caspase inhibition (**Fig. 3G-H**). In summary, these findings identify NF-κB as a key regulator of inflammatory gene expression during caspase-suppressed, drug-induced cell death in SCLC.

### The inflammatory response during ICD is MOMP independent

Mitochondrial Outer membrane permeabilization (MOMP) is the canonical initiating step of apoptosis in stressed cells. Given the tight connection between ICD-associated inflammatory signaling and MOMP (19,22,23,25,38), we investigated whether MOMP was necessary for NF-κB activation in SCLC. Therefore, we generated BAX/BAK KOs in two independent cell lines using CRISPR/Cas9 (**Supplementary Fig. 4A**). These cells displayed a significant reduction in cell death induction (**Fig. 4A-B**) and limited caspase activity during genotoxic stress (**Fig. 4C-D**). TMRM-based mitochondrial membrane potential measurements confirmed that the BAX/BAK KO cells maintain their mitochondrial membrane integrity under cytotoxic treatment compared to control cells (**Fig. 4E-F**). Interestingly, neither p65 translocation nor the induction of inflammatory signalling under ICD conditions was affected through the abrogation of MOMP (**Fig. 4G**, **Supplementary Fig. 4B-C**). As demonstrated above, prexasertib or etoposide treatment combined with caspase suppression induces delayed cell death kinetics (**Supplementary Fig. 1D-E**). Therefore, we hypothesized that delayed cell death could lead to sustained cellular stress and the activation of the ISR (39,40). Given that cell death induction is impaired in BAX/BAK KO cells we examined whether these cells could phenocopy the cellular stress conditions observed during caspase suppression. Indeed, BAX/BAK KO cells displayed pronounced CHOP accumulation, a downstream marker of ISR, following cytotoxic treatment, irrespective of additional caspase inhibition (**Fig. 4H, right**). Of note, control cell lines (eV) only demonstrated CHOP protein expression after cytotoxic treatment combined with caspase inhibition (**Fig. 4H, left**). To test whether upstream activation of inflammatory signalling could potentially converge on the induction of ISR we next added either a PERK inhibitor or momelotinib to the ICD regimen (**Fig. 4I**). Interestingly, both the PERK inhibitor GSK2656157 or the multikinase inhibitor with JAK1/2 and TBK1 activity, had a limited but reproducible effect and reduced the induction of CHOP (**Fig. 4I**), indicating JAK mediated PERK activation and vice versa. Thus, NF-κB activation occurs independently of canonical MOMP while induction of ISR during genotoxic stress and caspase inhibition may be associated with the perturbation of cell death kinetics.

**Figure 4:**
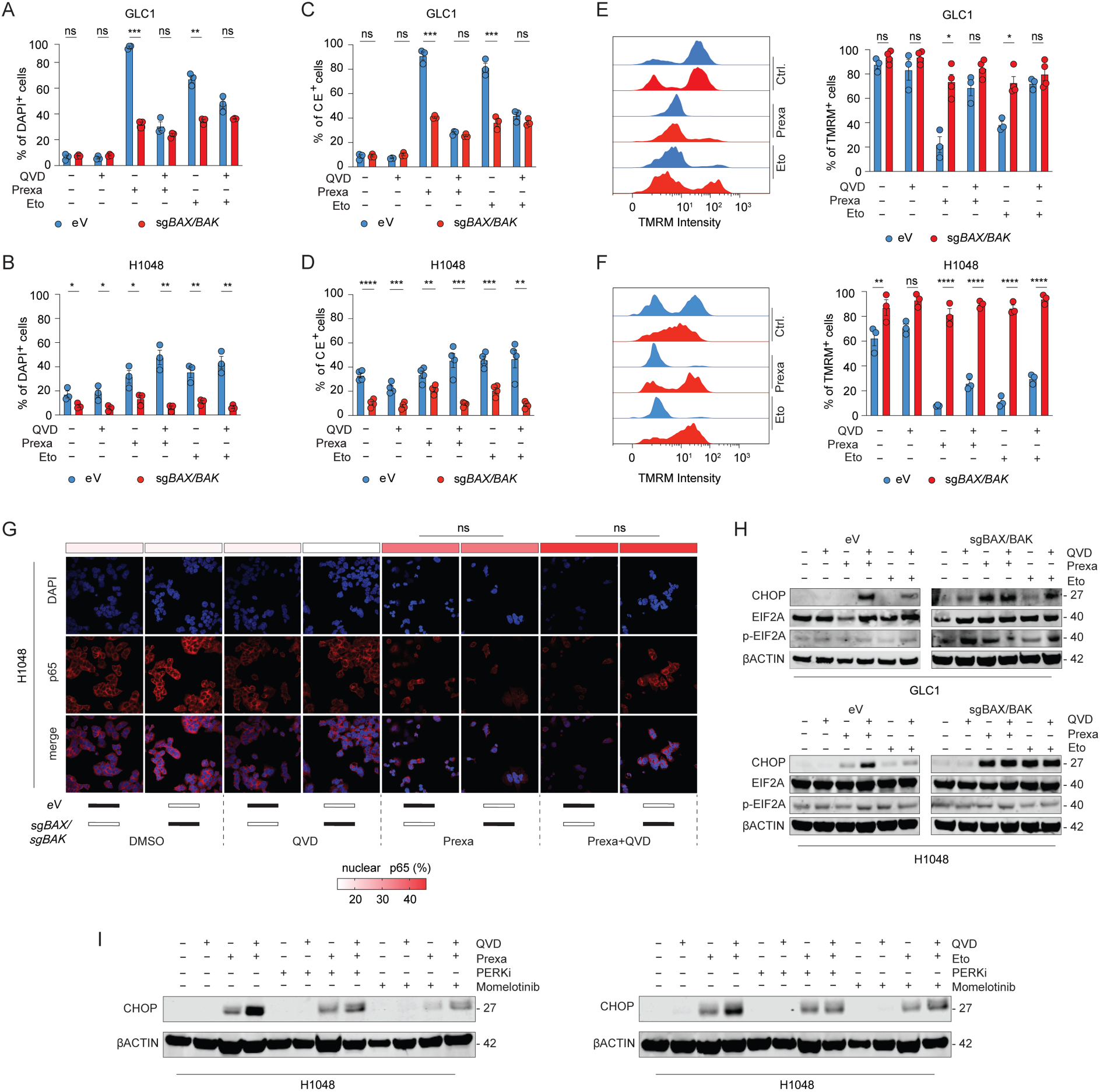
The inflammatory response during ICD is MOMP independent. **A**-**F** Flow cytometric analysis of GLC1 (**top**) and H1048 (**bottom**) BAX/BAK KO (sg*BAX*/sg*BAK*) and control (eV) cells using DAPI (**A-B**), CellEvent (caspase 3/7 activity) (**C-D**) or TMRM (**E-F**) treated with 300 nM prexasertib, 1µM etoposide and 10 µM QVD for 72h. **G** Immunofluorescence staining of p65 in H1048 BAX/BAK KO (sg*BAX/BAK*) and control (eV) cells after 48h of treatment with etoposide, prexasertib and QVD (63x magnification, n=3), quantification was done using Fiji. **H** Western Blot of GLC1 and H1048 BAX/BAK KO (sg*BAX/BAK*) and control (eV) cells after 48 h of treatment with etoposide, prexasertib and QVD (n=3). **I** Western Blot of H1048 after 48 h of treatment with prexasertib (**left**), etoposide (**right**) and QVD; pretreated with 1µM PERK inhibitor (GSK2656157) or 100 nM momelotinib for 24h (n=3). Statistical significance was tested by two-way ANOVA. For all graphs, error bars represent the SEM, and p-values are specified as ****p ≤0.001; ***p ≤0.001; **p ≤0.01; *p ≤0.05; ns=non-significant.

### Apoptotic caspases regulate tumor inflammation and chemotherapy response in vivo

To determine whether loss of caspase signalling alters SCLC tumor growth and therapeutic response to clinically relevant regimens in vivo, we implanted control (eV) and *Casp9*-deficient RP-derived cells into syngeneic mice (**Fig. 5A**). In the vehicle control treatment group Casp9KO cells showed a non-significant trend towards slower growth compared with control (eV) tumors (**Fig. 5B and Supplementary Fig. 5A**). Consistently, caspase suppression significantly reduced colony formation in three-dimensional in vitro assays (**Supplementary Fig. 5B-C**). To investigate whether *Casp9* deficiency in vivo would be already sufficient to induce inflammatory signatures in tumors independently of cytotoxic treatment, we performed bulk RNA sequencing of vehicle-treated tumors. Notably, *Casp9*-deficient tumors exhibited pronounced inflammatory transcriptional changes, including increased expression of interferon stimulated genes (ISGs) mirroring the in vitro effects obtained only in therapeutically stressed cells (**Fig. 5C**). Thus, the presence of the TME may contribute to the inflammatory processes observed in *Casp9*-deficient SCLC tumors.

**Figure 5:**
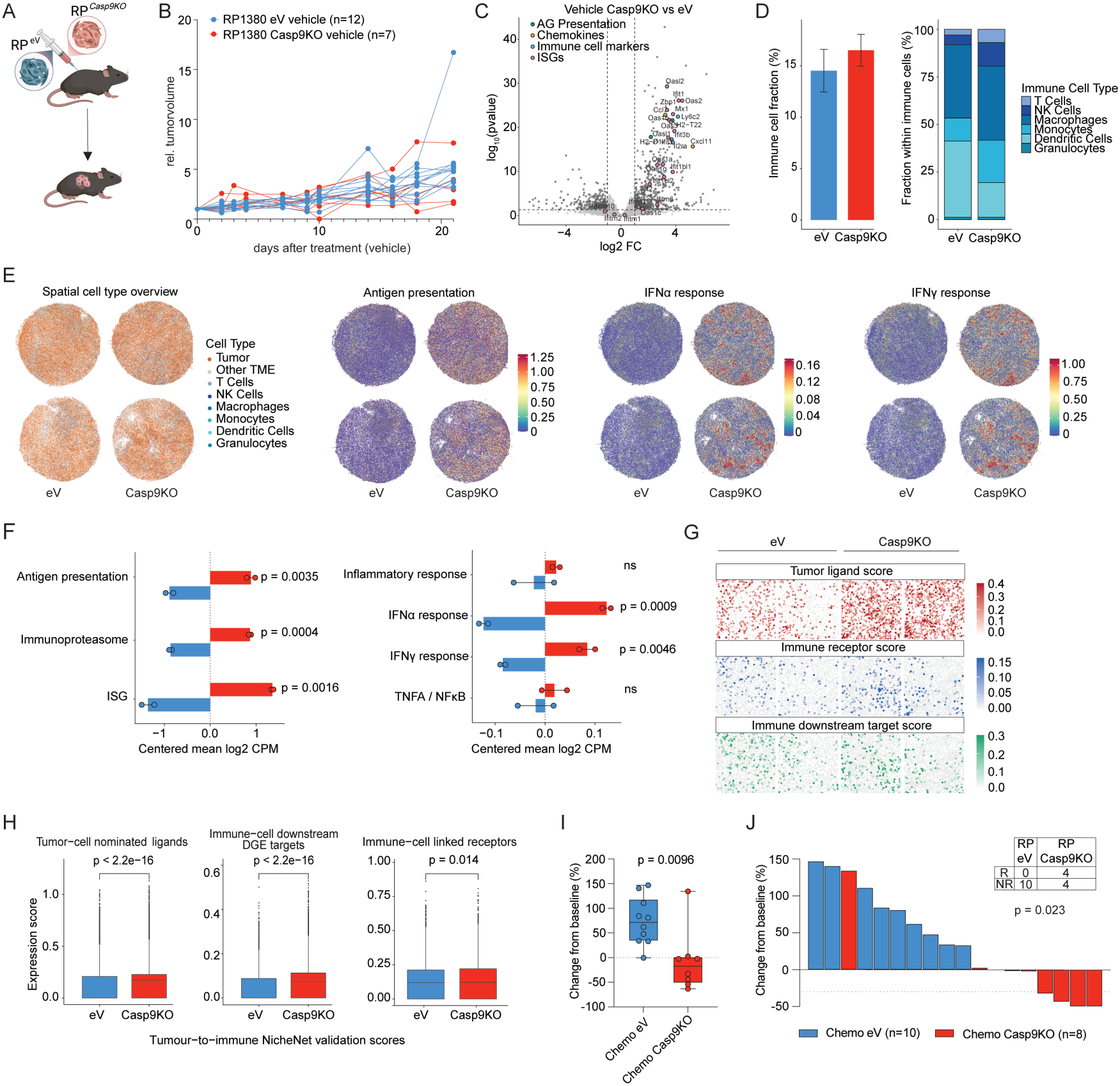
Apoptotic caspases regulate tumor inflammation and chemotherapy response in vivo. **A** Schematic of a syngeneic mouse model using RP cells in C57BL/6 mice. Created in BioRender. Sothyratnam, S. (2026) https://BioRender.com/8acvea7. **B** Relative tumor volume in eV and Casp9KO tumors from vehicle treated mice, two tumors per mouse. **C** Volcano plot of differentially expressed genes in vehicle treated Casp9KO tumors compared to control (eV), highlighting genes involved within certain pathways (n=4). **D** Immune cell fraction (**left**) and proportions of immune cells populations (**right**) of eV and Casp9KO vehicle treated tumors, obtained from spatial transcriptomics data (n=2). **E** Spatial analysis of cell types, antigens on presentation, IFNα, and IFNγ response in eV and Casp9KO vehicle treated tumors. **F** Pseudobulk quantification of the transcriptional programs shown in **E**, together with inflammatory response, TNFα/NF-κB signalling, immunoproteasome and ISG signatures. Expression is displayed as centered mean log₂ CPM (n = 2 tumors per condition). Statistical significance was assessed using the limma fry gene-set test. **G** Representative spatial areas of ligands expressed by tumor cells (**top**), immune-cell linked receptors expression (**middle**) and corresponding downstream targets activated in tumor cells (**bottom**), representative areas from **E**. **H** Corresponding NicheNet validation scores of samples in **G**. Statistical analysis was performed by exploratory cell-level Wilcoxon rank-sum test. **I-J** Changes in tumor volume from baseline for eV and Casp9KO tumors of mice treated with 5mg/kg Cisplatin and 10 mg/kg etoposide. Statistical analysis was performed by Welch’s t-test (**I**) or Fisher’s exact test (**J**).

To further delineate these in vivo effects, we performed spatial transcriptomic analyses (VisiumHD) and identified a modest increase in the immune cell fraction in *Casp9*-deficient tumors with a tendency toward higher proportions of monocytes, NK and T cells (**Fig. 5D**). Spatial mapping further identified immune-cell-associated signals distributed within tumor regions (**Fig. 5E**). Importantly, tumor-cell-associated regions in *Casp9*-deficient tumors exhibited increased expression signatures related to MHC class I antigen presentation and type I and II IFN responses (**Fig. 5E-F**). NF-κB signalling did not contribute to Casp9KO mediated tumor-intrinsic inflammation without further treatment (**Fig. 5F**). Complementary single cell RNA-seq analyses supported these inflammatory transcriptional changes (**Supplementary Fig. 5D-E)**. Together, these data suggest that *Casp9* deficiency is associated with both tumor-intrinsic inflammatory programs and alterations in the surrounding immune microenvironment.

To explore whether these inflammatory changes in *Casp9*-deficient tumor cells could contribute to transcriptional changes in immune cells, we next investigated potential tumor-to-immune communication using NicheNet. Based on single-cell RNA-seq data, we prioritized candidate tumor-derived ligands predicted to regulate differentially expressed target genes in immune cells. We subsequently mapped these candidate ligands, their predicted immune-cell target programs, and corresponding receptor expression onto the spatial transcriptomic data to examine their distribution within the TME (**Fig. 5G-H**). *Casp9*-deficient tumors exhibited increased expression of candidate tumor-derived ligands like *Cxcl10* (p=6e-0.5), *Ccl5* (p=0.0025), and *Ccl7* (p=0.0003) and higher scores for associated downstream target programs in immune cells, whereas differences in immune-cell receptor expression were less pronounced (**Fig. 5G-H, Supplementary Fig. 5F**). These observations are consistent with potential paracrine signalling between inflammatory tumor cells and neighboring immune populations, although the predicted interactions require functional validation. We next asked whether these intratumoral effects could also alter the response to clinically relevant cisplatin/etoposide-based chemotherapy. To address this, mice bearing control or *Casp9*-deficient tumors were treated with the chemotherapeutic regimen, and tumor volume changes were assessed relative to treatment baseline (**Fig. 5I-J**). Following chemotherapy, control (eV) tumors exhibited a mean increase in tumor volume of 74%, whereas Casp9-deficient tumors showed a mean reduction of 8%, representing a significant difference in treatment-associated tumor progression (p = 0.01; **Fig. 5I**). Notably, four of eight *Casp9*-deficient tumors exhibited tumor volume reductions exceeding 30% (**Fig. 5J**). To summarize, these findings demonstrate that *Casp9* deficiency is associated with an inflammatory tumor phenotype that shapes the TIME independently of chemotherapy and improved tumor control following cytotoxic treatment.

## Discussion

Here, we identify an unexpected role for apoptotic caspases in SCLC, demonstrating that caspase activity limits inflammatory signalling without being strictly required for therapy-induced cell death. Despite elevated basal caspase activity, SCLC cells retain the ability to undergo cell death following cytotoxic treatment when caspases are pharmacologically inhibited or *CASP9* is genetically depleted. Importantly, caspase suppression enhances inflammatory responses associated with immunogenic cell death (ICD), involving IFN- and NF-κB-associated transcriptional programs. Moreover, *BAX/BAK* depletion substantially reduces cell death without abolishing inflammatory activation, suggesting that these processes can be uncoupled. In vivo, caspase suppression promotes inflammatory changes in the TME and is associated with improved chemotherapy responses.

A central finding of our study is the distinction between BAX/BAK-dependent mitochondrial apoptosis and downstream caspase activation. While caspase inhibition or *CASP9* depletion did not prevent drug-induced cell death, *BAX/BAK* depletion substantially reduced it, suggesting that SCLC cells can undergo BAX/BAK-dependent but at least partially caspase-independent cell death. Interestingly, inflammatory signalling remained largely unaffected by *BAX/BAK* depletion, indicating that inflammatory activation does not strictly require mitochondrial apoptotic signalling. Previous studies have linked caspase inhibition to MOMP-dependent inflammation and alternative forms of cell death (20–25,38). Our findings extend these observations by suggesting that inflammatory responses and cell death execution can be partially uncoupled in SCLC, potentially allowing therapeutic stress to induce inflammatory programs independently of the completion of cell death.

Mechanistically, our findings identify NF-κB as an important regulator of inflammatory signalling following caspase suppression. Genetic depletion of *RELA* substantially reduced the induction of *CXCL10* and *CCL5*, whereas disruption of *STING*, *MAVS*, or *TLR3* did not significantly attenuate the inflammatory response under the conditions tested. This contrasts with previous studies implicating innate nucleic acid-sensing pathways in caspase inhibition-associated inflammation and ICD (22–25,38). Although apoptotic caspases are known to restrict inflammation through the cleavage of innate immune signalling components, including cGAS and MAVS (19,24,41), the upstream mechanisms responsible for NF-κB activation in SCLC remain unclear. Furthermore, pharmacological inhibition of JAK-associated signalling reduced inflammatory gene expression without substantially affecting cell death, supporting the partial independence of these processes.

One possible explanation is that impaired apoptotic execution prolongs cellular stress responses. Consistent with this hypothesis, CHOP, a transcription factor associated with the integrated stress response (ISR), accumulated following cytotoxic treatment combined with caspase inhibition and in *BAX*/*BAK*-deficient cells even without additional caspase suppression. Previous studies have linked ER stress and ISR-associated pathways to NF-κB and JAK/STAT signalling (26,28,40,42–48). In our experiments, pharmacological inhibition of PERK or JAK-associated signalling partially reduced CHOP accumulation. However, whether prolonged cellular stress directly contributes to inflammatory activation or represents a parallel consequence of impaired apoptotic execution remains unclear.

Beyond these cell-intrinsic mechanisms, our findings suggest that apoptotic caspases influence tumor inflammation in vivo. Combined prexasertib and emricasan treatment increased intratumoral T-cell abundance in an autochthonous SCLC model. Importantly, *Casp9*-deficient tumors exhibited inflammatory and antigen-presentation-associated transcriptional programs even in the absence of chemotherapy. Spatial and single-nuclei transcriptomic analyses further suggested alterations in immune-cell composition and potential tumor-to-immune communication. While untreated *Casp9*-deficient tumors showed only a non-significant trend toward slower growth, they exhibited significantly improved tumor control following cisplatin-etoposide treatment. These findings raise the possibility that loss of caspase activity establishes an inflammatory tumor state that influences subsequent therapeutic responses. Although our findings support inflammatory mechanisms associated with ICD, the causal contributions of individual immune subsets to enhanced therapeutic efficacy remain to be elucidated. In line with previous studies demonstrating macrophage, monocyte, and T-cell activation under ICD conditions, these populations represented the primary immune subsets enriched in our study (23,49).

Collectively, our study identifies apoptotic caspases as regulators of inflammatory signalling and tumor immunogenicity in SCLC. By enhancing inflammatory responses without preventing drug-induced cell death, caspase inhibition may represent a promising strategy to promote ICD-associated inflammation and improve therapeutic responses in immunologically cold SCLC tumors.

## Supporting information

Supplementary Table S2_GSEA

Supplementary Table S1_GO_TERM

## AI Statement

During the preparation of this work, the authors used ChatGPT and DeepL to assist with language editing and improving the clarity of the manuscript. Generative AI was additionally used to assist with code development and debugging for bioinformatic analyses. All AI-assisted outputs were reviewed, edited and validated by the authors as appropriate. The authors take full responsibility for the content of the published article.

## Acknowledgements

We would like to thank Joel S Riley for providing us with plasmids. We thank the CECAD Imaging Facility for their contributions to this work. We thank Prof. Alessandro Annibaldi for the use of their Incucyte device for the live-cell imaging experiments. We also thank the computing center of the University of Cologne (RRZK) for providing the CPU time on the DFG-funded supercomputer ’RAMSES’.

