## Supplementary Figure 1-5 for "Apoptotic Caspases Limit Drug-Induced Inflammatory Response in Small Cell Lung Cancer"

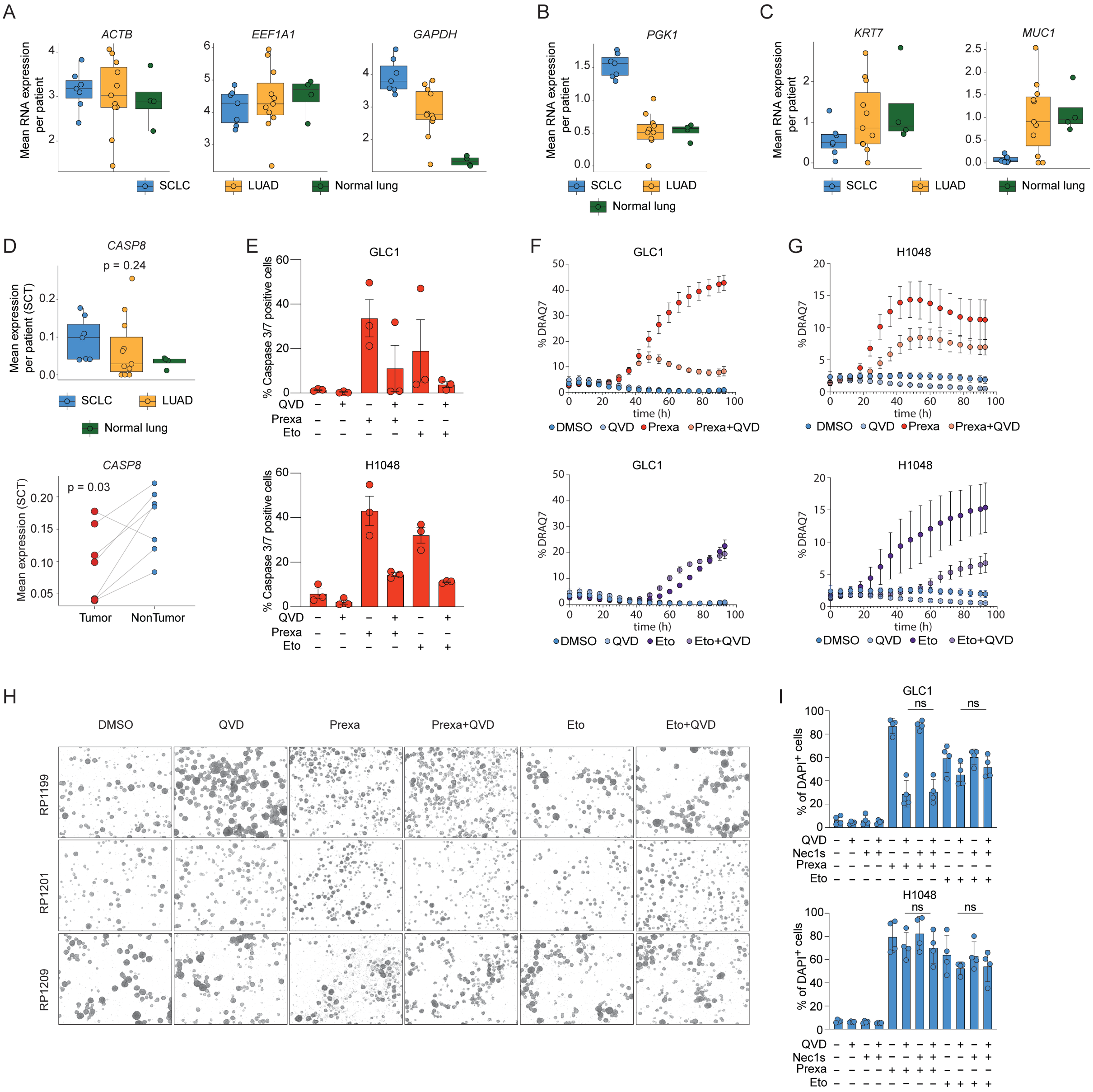


**Supplementary Figure 1: SCLC cells undergo cell death despite the suppression of caspase activity**. **A-C** Expression of housekeeping genes (**A**), SCLC (**B**) and LUAD (**C**) specific genes in tumor cells or epithelial cells (for normal lung) across entities. Data were obtained from single-cell RNA Sequencing data of 7 SCLC and 12 LUAD patients and four tumor-adjacent normal lung samples from treatment-naïve patients from Chan et al. (2021). **D** Expression of *CASP8* in tumor cells or epithelial cells (for normal lung) across entities (**top**) and paired tumor vs non-tumor expression per SCLC patient (**bottom**). Statistical significance was tested by Kruskal-Wallis test or Wilcoxon signed-rank test. **E** Analysis of caspase activity of GLC1 (**top**) and H1048 (**bottom**) treated with 300 nM prexasertib, 1 µM etoposide and 10 µM QVD. Quantification of images from **Fig. 1E-F**, caspase 3/7 signal was normalized to the confluency (n=3). **F-G** Analysis of cell death (DRAQ7) of GLC1 (**F**) and H1048 (**G**) treated with prexasertib (**top**), etoposide (**bottom**) and QVD by live-cell imaging for 48h (left, 10x magnification). Quantification of images, DRAQ7 signal was normalized to the confluency (n=3). **H** Images of murine SCLC spheroid cell lines treated with prexasertib, etoposide and QVD (4x magnification). **I** Cell death (DAPI) in GLC1 (**top**) and H1048 (**bottom**) treated with prexasertib, etoposide, QVD and Nec1s was measured by flow cytometry after 72h (n=3). Statistical significance was tested by unpaired t-test. For all graphs, error bars represent the SEM, and p-values are specified as ns=non-significant.

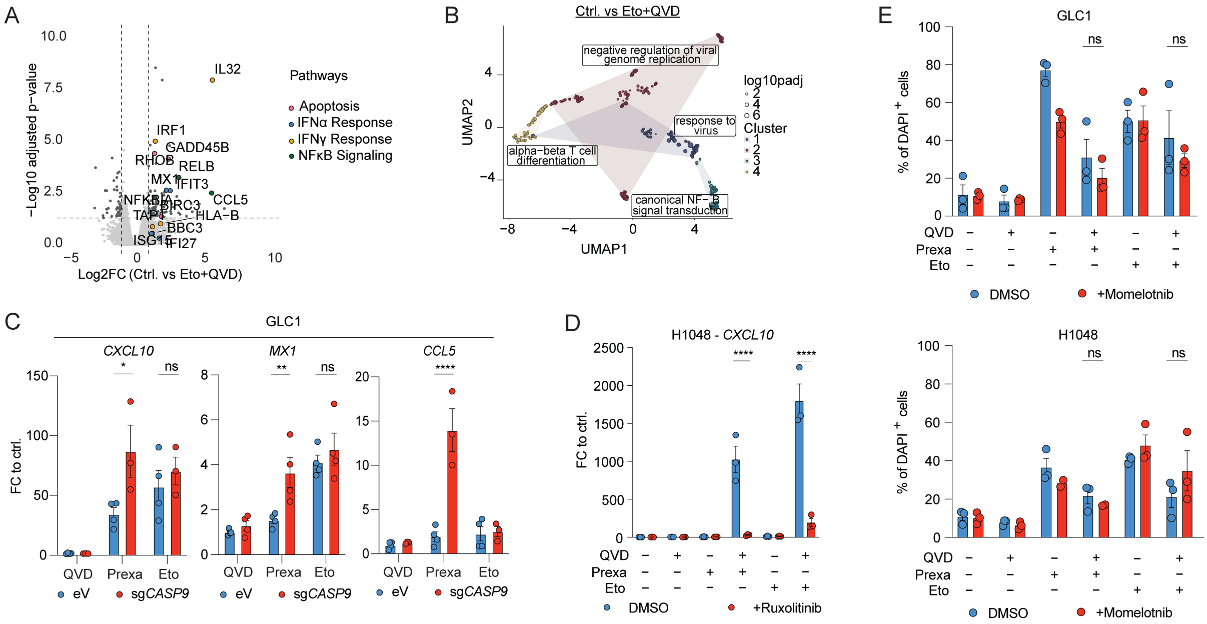



**Supplementary Figure 2: Caspase inhibition enhances cytotoxic stress-associated inflammatory responses in SCLC. A-B** Volcano plot of differentially expressed genes (**A**) and semantic similarity plot depicting significantly enriched GO terms (**B**) in GLC1, H1048, H82, and H1092 after 48h of treatment with 1 µM etoposide and 10 µM QVD with highlighted genes for apoptosis, IFNα, IFNγ and NF-κB signalling (**A**) and highlights for the most significant biological pathways per cluster (**B**) compared to control samples (**A**). **C** Expression of inflammatory markers in GLC1 control (eV) or CASP9KO cells after 48h of treatment with prexasertib (300 nM), etoposide and QVD detected by RT-qPCR (n=3). **D** Expression of inflammatory markers in H1048 after 48h of treatment with prexasertib, etoposide and QVD and 24h pretreatment with 1 µM ruxolitinib. **E** Cell death (DAPI) in GLC1 (**top**) and H1048 (**bottom**) treated with prexasertib, etoposide, QVD and 24h pretreatment with 1 µM momelotinib was measured by flow cytometry after 72h (n=3). Statistical significance was tested by two-way ANOVA. For all graphs, error bars represent the SEM, and p-values are specified as ****$p \leq 0.001$; ***$p \leq 0.001$; **$p \leq 0.01$; *$p \leq 0.05$; ns=non-significant.

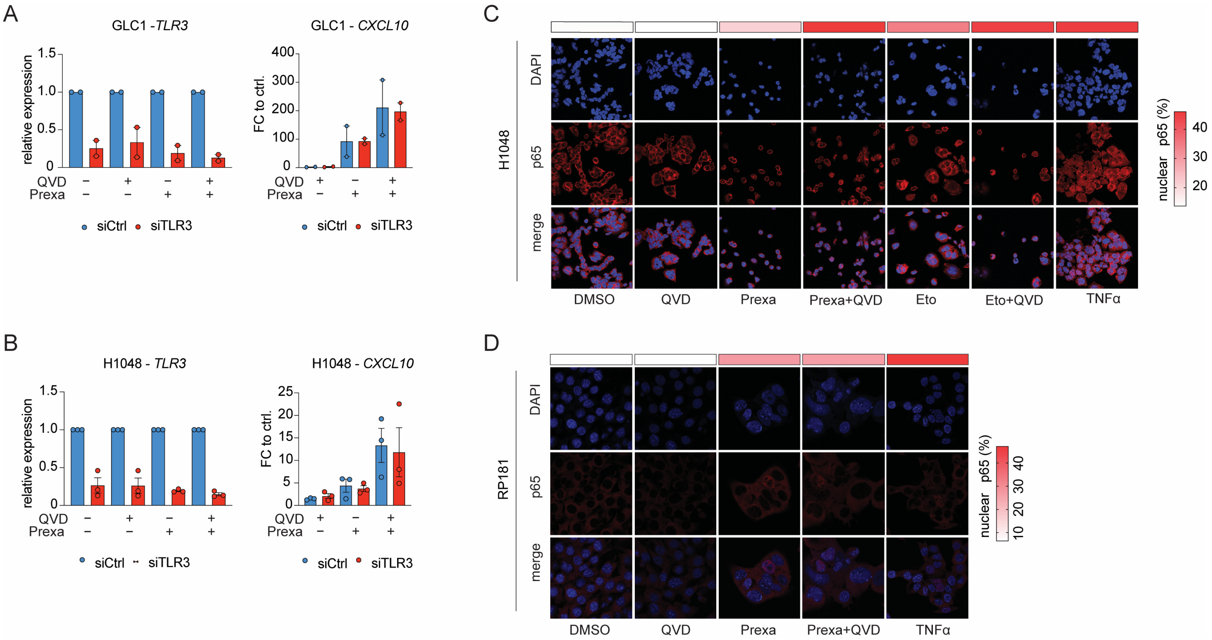


**Supplementary Figure 3: NF-κB is a key regulator of the inflammatory response during ICD. A-B** QPCR of GLC1 (**A**) and H1048 (**B**) cells after 24h incubation with 10 pmol control or TLR3 siRNA and 48h of treatment with 300 nM prexasertib and 10 µM QVD for *CXCL10* and *TLR3* (n=2 (**A**), n=3(**B**)). **C-D** Immunofluorescence staining of p65 in H1048 (**C**) and RP181 (**D**) after 48h of treatment with etoposide (1µM), prexasertib and QVD or 4h with 20 ng/ml TNFa (60x magnification, n=3), quantification was done using Fiji.

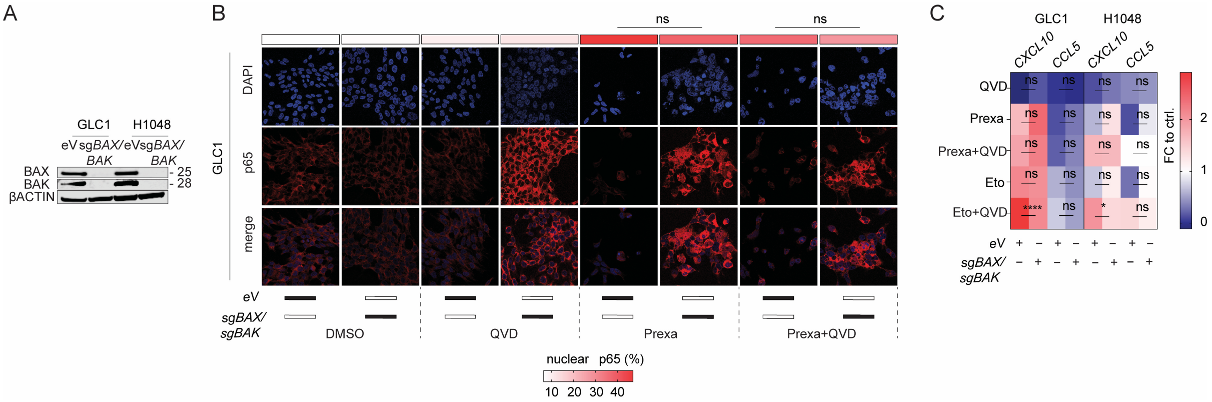


**Supplementary Figure 4: The inflammatory response during ICD is MOMP independent.**
**A** Western Blot for GLC1 and H1048 BAX/BAK KO cells (sg*BAX*/sg*BAK*)**.**
**B** Immunofluorescence staining of p65 in GLC1 BAX/BAK KO and control (eV) cells after 48h of treatment with 300 nM prexasertib, 1 µM etoposide and 10µM QVD or 4h with 20 ng/ml TNFa (60x magnification, n=3), quantification was done using Fiji. Statistical significance was tested by unpaired t-test. **C** QPCR of GLC1 and H1048 control (eV) and sgBAX/BAK cells after 48h of treatment with Etoposide, Prexasertib and QVD for *CXCL10* and *CCL5* (n=3). Statistical significance was tested by two-way ANOVA. For all graphs, error bars represent

the SEM, and p-values are specified as ****p ≤0.001; ***p ≤0.001; **p ≤0.01; *p ≤0.05; ns=non-significant.

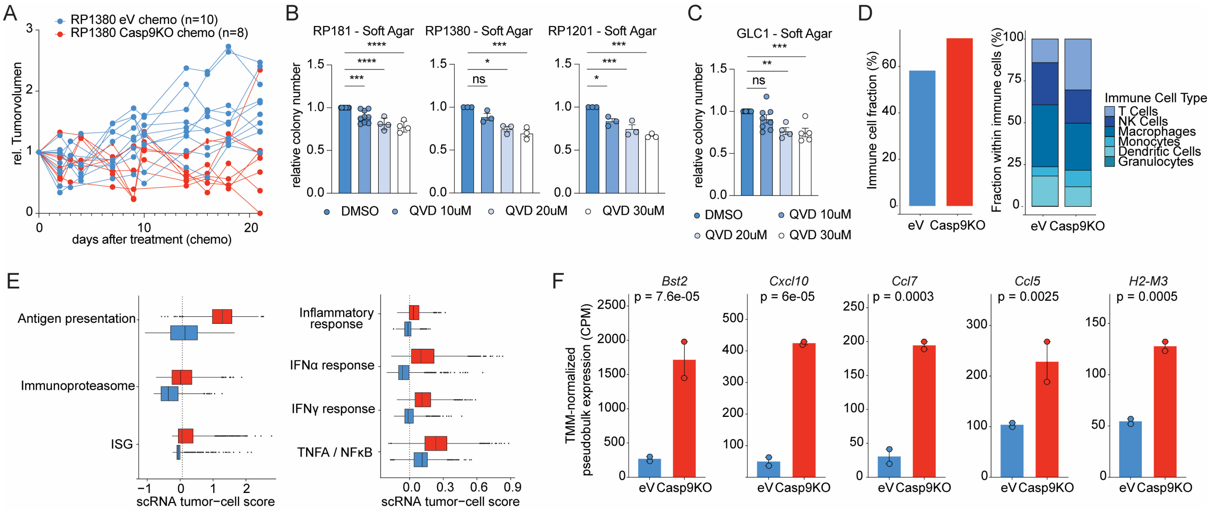


**Supplementary Figure 5: Apoptotic caspases regulate tumor inflammation and chemotherapy response in vivo.** **A** Relative tumor volume in eV and Casp9KO tumors from mice treated with with 5mg/kg Cisplatin and 10 mg/kg etoposide, two tumors per mouse. **B-C** Relative colony number of murine SCLC cell lines (**B**), GLC1 (**C**) after growing in soft agar for 10 days, treated with 10 µM, 20 µM or 30 µM QVD. Statistical significance was tested by two-way ANOVA. **D** Immune cell fraction (**left**) and distribution of immune cells populations (**right**) of vehicle treated eV and Casp9KO tumors, obtained from single cell RNA-Seq data (n=1). **E** GSEA of tumor cells in vehicle treated eV and Casp9KO tumors, obtained from single cell RNA-Seq data. **F** Top 5 differentially expressed tumor derived candidate ligands derived from NicheNet analysis of spatial RNA-Seq data in **Fig. 5** (n=2). Statistical significance was tested by Wilcoxon rank-sum test. For all graphs, error bars represent the SEM, and p-values are specified as ****p ≤0.001; ***p ≤0.001; **p ≤0.01; *p ≤0.05; ns=non-significant.
